# Quadruplex library construction enables accurate four-copy consensus sequencing

**DOI:** 10.64898/2026.11.29.770069

**Authors:** Allison Brookhart, Christophe Georgescu, Aziz M. Al‘Khafaji

## Abstract

Single-molecule sequencing platforms generate long reads at high throughput, but the accuracy of a single pass over a molecule is limited. On Oxford Nanopore Technologies (ONT) instruments, consensus approaches rely either on stochastic capture of both strands of a molecule (duplex sequencing) or on rolling-circle amplification, which produces a variable number of copies per read. Here we present quadruplex library construction and consensus sequencing, in which protelomerase-mediated hairpin formation and strand-displacement synthesis deterministically convert amplicons into a single molecule containing four copies of the insert in alternating orientation. Across a synthetic template, bulk cDNA and a 10x Genomics single-cell cDNA library, 39-50% of reads contained four full-length copies, with four-copy consensus reads having mean error rates of 0.09% (approximately Q30) on the synthetic template and 0.34% on single-cell cDNA, compared respectively with 0.65% and 0.79% for single-pass reads.

## Introduction

Single-molecule sequencing platforms generate long reads at scale, though the accuracy of a single pass over a molecule is limited^1^. A common approach to increase base-calling accuracy is by reading each molecule multiple times, thereby enabling consensus correction^2,3^. Duplex sequencing, which captures sequencing information from both sense and antisense of a DNA molecule, raises accuracy from approximately Q20 to approximately Q39 in sequencing by expansion (SBX)^4,5^ and to approximately Q30 on ONT instruments^6^. The original ONT 2D chemistry linked the two strands of each molecule with a hairpin adapter, so that the template and complement strands passed through the pore consecutively and were combined into a consensus read^7,8^. ONT later replaced this design with the 1D^2^ approach^8^ and, more recently, duplex sequencing, in which the strands are not linked and duplex reads arise when a pore captures the complementary strand immediately after the first, though this occurs in under 10% to approximately 20% of reads, depending on library type^9,10^.

While advantageous, consensus calling from duplexed molecules is limited as majority calls can not be made when there is disagreement between the paired reads. Pacific Biosciences (PacBio) HiFi reads reach Q30 through multipass circular consensus sequencing^2^, and the rolling-circle method R2C2 exceeds Q40 when combined with unique molecular identifiers (UMIs) on ONT^11^. R2C2 reads, however, are biased against longer molecules^12^ and often contain suboptimal numbers of copies ranging from fewer than one to more than 20 copies of the insert^11,13,14^, consuming sequencing output and ultimately reducing the number of consensus reads obtained per flow cell^13^.

Here we present quadruplex library construction, which produces molecules designed to contain four copies of each insert in alternating orientations. A fixed copy number is intended to balance the total sequencing yield against the number of passes available for consensus, and keeps read length proportional to insert length. We applied the method to three libraries: a 1 kb synthetic template, bulk cDNA from HEK293T cells amplified with 39 unique dual indexes, and a 10x Genomics 3′ single-cell cDNA library from peripheral blood mononuclear cells (PBMCs) that had also been sequenced on PacBio (using MAS-seq^15^, commercialized as Kinnex) and Illumina instruments. For each library, we compared quadruplex reads with single-pass (simplex) ONT reads.

## Results

Quadruplex libraries are prepared in four enzymatic steps (Fig. 1a). First, the input library is amplified with primers that add a TelA protelomerase recognition site to each end; one primer carries a sample index and the other at least one deoxyuridine. Following amplification, addition of TelA protelomerase cleaves both recognition sites and joins the cut ends, forming a covalently closed linear molecule with hairpin ends, and T5 exonuclease digests molecules that fail to covalently circularize. Next, excision of the deoxyuridine by USER enzyme mix (uracil DNA glycosylase and endonuclease VIII) creates a gap in one hairpin. Following gap formation, addition of phi29 DNA polymerase results in extension from the 3’ end, displacing the complementary strand and copying the entire molecule to form a hairpin containing two copies of the sense and antisense strand. The quadruplexed product is subsequently dA-tailed and ligated to the ONT sequencing adapter, and each molecule is read in a single pass through four copies of the insert in alternating orientation.

**Fig. 1.**
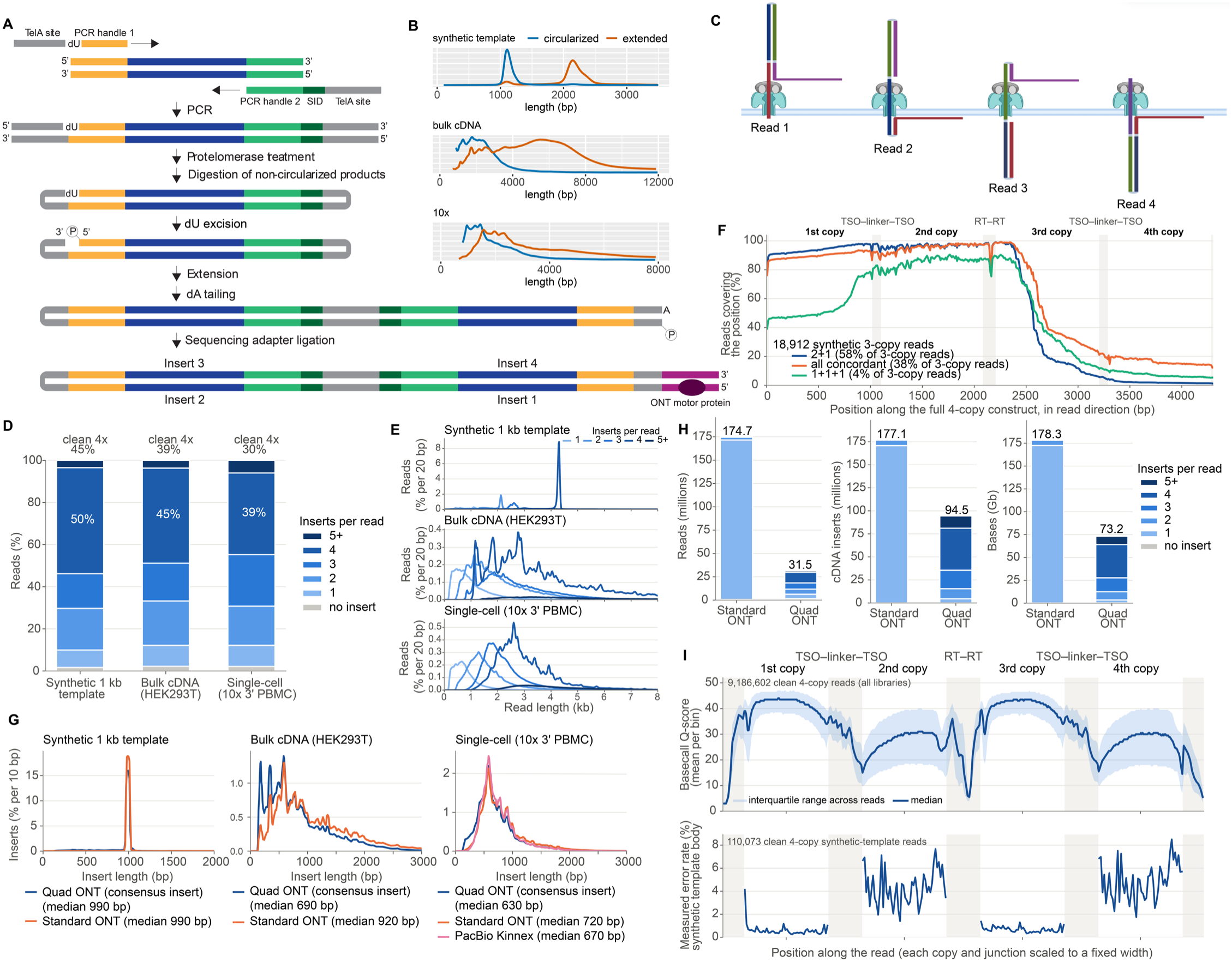
Quadruplex library construction yields four-copy reads. **a**, Library construction. PCR adds TelA recognition sites, a sample index (SID) and at least one deoxyuridine (dU); TelA protelomerase forms hairpin ends, USER enzyme produces a gap in one hairpin at the dU and phi29 DNA polymerase copies the molecule by strand displacement, producing a hairpin that is read as four copies of the insert in alternating orientation. **b**, TapeStation electropherograms of circularized and extended products of the synthetic template, bulk cDNA and single-cell libraries. **c**, Proposed structure of a four-copy molecule during translocation through the pore. **d**, Reads by number of insert copies. Values within bars, reads with four copies; values above bars, concordant four-copy reads (pairwise identity between copies of at least 0.85). **e**, Read length distributions for each library, colored by the number of insert copies per read. **f**, Coverage along the synthetic template of three-copy reads, colored by concordance. **g**, Insert length distributions for quadruplex and simplex ONT reads and for PacBio Kinnex reads of the single-cell library; medians are given in the keys. **h**, Reads, insert copies and bases from one PromethION flow cell per pool, colored by the number of insert copies per read. **i**, Mean basecall quality score along four-copy reads of the synthetic template, by position in the read.

Circularization and exonuclease treatment retained 40-56% of input DNA, and extension doubled the length of circularized molecules (Fig. 1b). We sequenced the three quadruplex libraries on one PromethION flow cell and the three simplex libraries on a second (Fig. 1c). Four full-length copies were detected in 50%, 45% and 39% of reads from the synthetic template, bulk cDNA and single-cell libraries, respectively (Fig. 1d), and 45%, 39% and 30% of reads contained four concordant copies (pairwise identity of at least 0.85; hereafter, concordant four-copy reads), for a total of 9.2 million concordant four-copy reads (Supplementary Table 1). Most remaining reads contained two or three copies, together approximately 40% of reads across libraries (Fig. 1d-f). Two-copy reads may derive products that were improperly circularized or extended, which are visible at low abundance in the TapeStation traces (Fig. 1b). No product of the length expected for three copies was visible in the TapeStation traces; three-copy reads were approximately 2.5 kb instead of the expected 3.1 kb (Fig. 1e) and contained two full length copies followed by a truncated third (Fig. 1f). We therefore propose that three-copy reads are four-copy molecules whose final segment was not sequenced appropriately, consistent with the faster translocation and missed bases reported downstream of inverted duplications in genomic DNA^16^.

Median insert length was 990 bp for both quadruplex and simplex reads of the synthetic template, and shorter for quadruplex than for simplex reads of bulk cDNA (690 versus 920 bp) and single-cell cDNA (630 versus 720 bp); PacBio reads of the single-cell library had a median insert length of 670 bp (Fig. 1g). While not tested directly, the shorter cDNA inserts are likely impacted by the size selection during bead cleanup as the molecular weight of quadruplexed molecules is twice that of their simplex counterparts. In the bulk cDNA library, the shorter median insert length of quadruplex reads show enrichment of snaR (115 nt) and Alu (345 nt) sequences relative to the simplex library. This is more likely to result from size selection than from a length limit of the method, given the processivity of phi29 DNA polymerase^17,18^. After adapter ligation, the bead cleanup retains <350bp molecules less efficiently in simplex form than in quadruplex form, in which each molecule is twice as long. Over 72 h, the quadruplex flow cell produced 31.5 million reads (94.5 million insert copies; 73.2 Gb), compared with 174.7 million reads (178.3 Gb) from the simplex flow cell (Fig. 1h), and the number of available pores declined faster on the quadruplex flow cell (Supplementary Fig. 1), likely due to a higher proportion of adapter-only reads and to pore obstruction related to secondary structure.

To generate consensus reads, we split each read into copies at the adapter junctions, oriented the copies to the same strand and combined them by quality-weighted partial order alignment (Supplementary Fig. 2). Consensus reads had lower error rates than simplex reads in all three libraries. On the synthetic template, excluding the poly(A) tail and the template’s first 15 bases, the mean error rate was 0.65% for simplex reads, 0.59% for the first copy of concordant four-copy reads and 0.09% (approximately Q30) for their consensus (Fig. 2a). Against GRCh38, the mean error rate for bulk cDNA was 0.68% for simplex reads, 0.65% for the first copy of concordant four-copy reads and 0.33% for their consensus; for single-cell cDNA, it was 0.79% for simplex reads, 0.63% for the first copy and 0.34% for the consensus, compared with 0.27% for PacBio Kinnex reads of the same library (Fig. 2a). The first copy of concordant four-copy reads had a lower error rate than simplex reads in all three libraries, although both are single passes through the pore. We attribute this to selection, as concordant reads are by definition those whose copies agree with one another and therefore exclude reads with a poorly called pass. The consensus error rates reported here are for this selected population, which made up 30-45% of reads for each library. The higher error rates measured for cDNA than for the synthetic template do not necessarily reflect lower sequencing accuracy and could simply be due to native sequence variation relative to the reference, because cDNA reads are aligned to a reference genome and not to the sequence of the molecules themselves. Apparent errors in cDNA reads therefore include reverse transcription and PCR errors and true differences from the reference, such as RNA editing and germline variants, which consensus cannot remove. The cDNA values are thus upper bounds on the sequencing error rate, for PacBio reads as well as for quadruplex consensus reads. Consensus lowered the mean error rate within every read class in every library (Fig. 2a). Interestingly, consensus of two- and three-copy reads (0.46-0.78% error) did not reach the accuracy of four-copy reads and was in several cases no more accurate, or only marginally more accurate, than simplex reads (Fig. 2a), possibly because of the copy-position effects described below. Insertions, deletions and mismatches were observed in every library. On the synthetic template, simplex reads and the first copy of quadruplex reads had broadly similar mismatch spectra, dominated by G-to-A, C-to-T and A-to-G substitutions (Supplementary Fig. 3). Consensus reduced all mismatch types; G-to-A and C-to-T substitutions remained the most frequent and together accounted for half of all mismatches. Because the synthetic template is a PCR product, these substitutions cannot be attributed to RNA editing; however, they come from a single 1-kb template of limited sequence diversity and are not a complete catalog of error types.

**Fig. 2.**
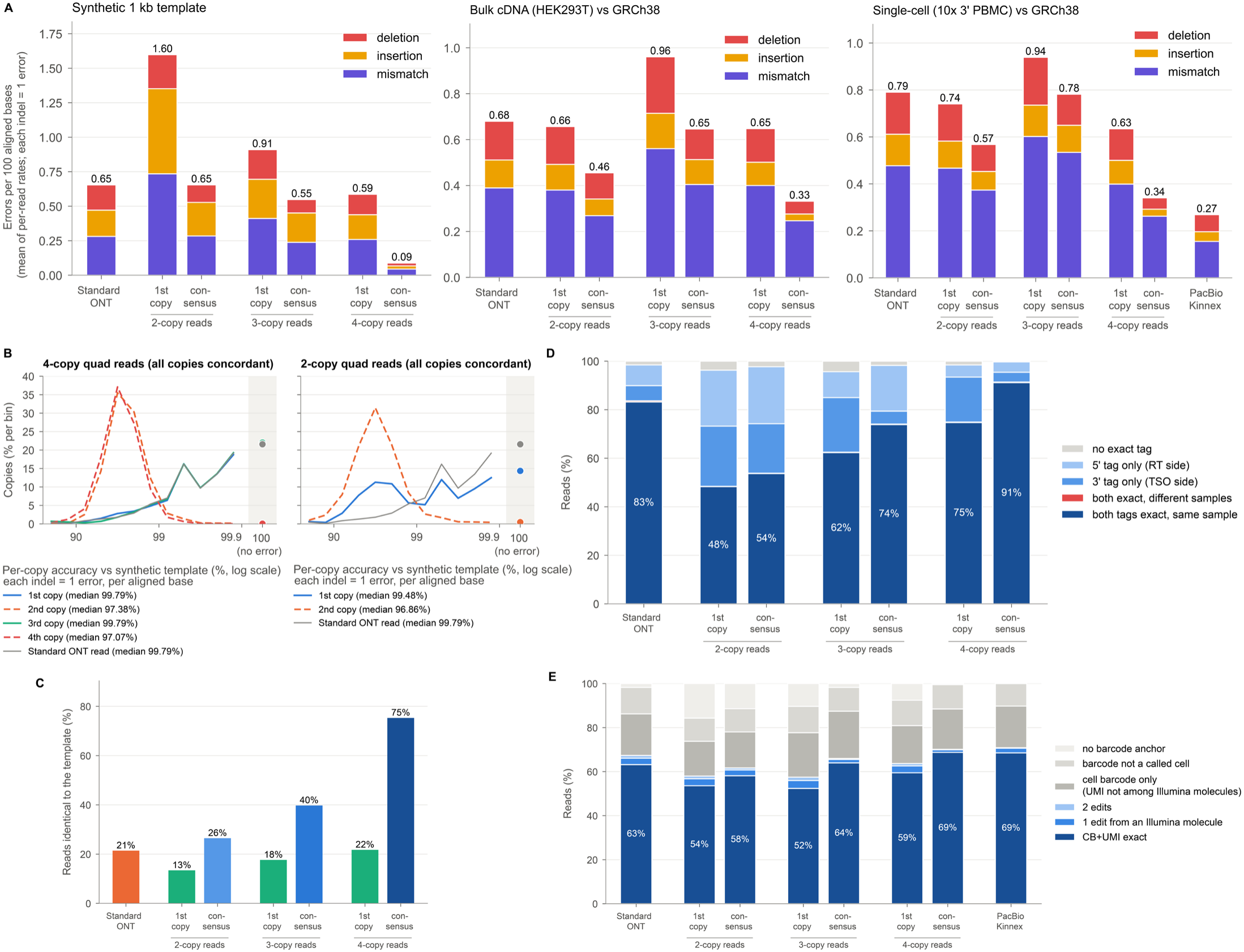
Accuracy of quadruplex consensus reads. **a**, Errors per 100 aligned bases (mean of per-read rates; each insertion or deletion counted once) for simplex reads and the first copy and the consensus of two-, three- and four-copy reads from the synthetic template, bulk cDNA and the single-cell library, with PacBio Kinnex reads of the single-cell library. In a and c–e, the two-, three- and four-copy classes comprise only reads whose copies were all concordant, and first-copy and consensus values are from the same reads. Rates on the synthetic template are from all passing reads; rates against GRCh38 are from a random subset of reads of each library. **b**, Accuracy of each copy against the synthetic template for concordant four-copy and two-copy reads, and of simplex reads; points at right, copies with no errors. **c**, Synthetic-template reads identical to the reference, excluding the poly(A) tail. **d**, Bulk cDNA reads by dual-index outcome. **e**, Single-cell reads by cell barcode and UMI outcome, compared to molecules called from Illumina data.

Notably, accuracy depended on copy position. In concordant four-copy reads of the synthetic template, median accuracy was 99.79% for the first and third copies, similar to that of simplex reads, but 97.38% and 97.07% for the second and fourth copies (Fig. 2b). In two-copy reads, the first copy was likewise more accurate than the second, although its accuracy was bimodal (Fig. 2b), consistent with approximately half of these reads carrying only a partial first copy. Basecall quality decreased further at each junction between copies, where the adapters and protelomerase recognition sites lie, and was lowest at the midpoint of the read, between the second and third copies (Fig. 1i). A similar loss of accuracy downstream of inverted duplications in genomic DNA has been attributed to secondary structure forming on the trans side of the pore, which pulls on the translocating strand and accelerates translocation, producing basecalling errors and missed bases that begin at the junction and extend into the inverted copy^16^. We hypothesize that the same mechanism affects the second and fourth copies, each of which follows a complementary strand that is free on the trans side of pore (Fig. 1c); this would explain both their lower accuracy and the position of the lowest-quality region.

Lower error rates in quadruplex consensus reads increased the fraction of reads usable without further correction. On the synthetic template, 75% of four-copy consensus reads matched the reference exactly outside the poly(A) tail and the first 15 bases, compared with 21% of simplex reads (Fig. 2c). Consensus also approximately doubled the fraction of two- and three-copy reads that were error-free over the same region (from 13% to 26% and from 18% to 40%, respectively; Fig. 2c), although these reads were less accurate overall. In the bulk cDNA library, both 14-bp sample indexes were error-free in 91% of four-copy consensus reads and 83% of simplex reads (Fig. 2d). In the single-cell library, 69% of four-copy consensus reads carried a cell barcode and UMI that exactly matched a molecule called from Illumina data, compared with 63% of simplex reads and 69% of PacBio reads (Fig. 2e). On all three platforms, most reads without an exact match either carried a called cell barcode with a UMI not among the Illumina molecules (approximately 18%), which may reflect molecules not sampled by Illumina sequencing, or a barcode not among called cells (approximately 11%), which may reflect ambient RNA or empty droplets rather than sequencing error; the remainder carried a cell barcode or UMI within one or two edits of a called sequence or lacked a detectable barcode anchor (Fig. 2e). Gene-level expression estimated from quadruplex reads correlated with that from simplex reads (Pearson *r* = 0.996) and PacBio reads (*r* = 0.991; Supplementary Fig. 4). Illumina gene expression correlated less strongly with simplex ONT, quadruplex ONT and PacBio (*r* = 0.979, 0.977 and 0.977, respectively) than the long-read datasets did with one another, which may reflect differences in library construction, sequencing and gene quantification.

## Discussion

Quadruplex library construction produces fixed-copy-number templates for intramolecular consensus on ONT instruments with approximately 6 hours of library preparation. Quadruplex sequencing is an attractive approach where highly accurate long reads are required, such as single-cell isoform sequencing, where cell barcodes and UMIs must be read without error; immune receptor repertoires, in which paired chains and CDR3 sequences must be resolved exactly; variant libraries for deep mutational scanning; full-length 16S rRNA and other marker-gene amplicons; HLA typing; and amplicon-based pathogen surveillance. Replacing the initial PCR with ligation or tagmentation of adapters carrying protelomerase recognition sites would extend the method to native genomic DNA and cell-free DNA. This demonstrated quadruplex approach has several opportunities for optimization. Concordant four-copy reads made up 30-45% of reads, and the quadruplex flow cell produced 41% of the base output of simplex flow cell, highlighting enzymatic and sequencing efficiencies to improve. The second and fourth copies were less accurate than the first and third; adapters or pore chemistries that limit secondary structure on the trans side, and basecalling models trained on quadruplex reads, may close this gap. By deterministically generating four copies of each insert, quadruplex sequencing strikes an ideal balance of consensus error correction and read output. As insert length, indexing and copy structure are set during library construction, the approach can be configured to the adapter structure, read length and throughput that a given application or sequencer requires. This extensibility allows quadruplex sequencing to be adapted as sequencers continue to improve in read length and output, providing a route to high-accuracy reads on successive generations of sequencing instruments.

## Methods

### Synthetic template preparation

Plasmid (HACL1-204; synthesized by Ribbon Biosciences) was diluted to 2 ng/μl in nuclease-free water (NFW). Amplification was performed as follows: 12.5 μl KAPA HiFi HotStart ReadyMix (Roche, 07958935001), 2 μl plasmid, 2 μl 5 μM primer mix (Ribbon_Kinnex_Adapter mix), 2.5 μl 10X SYBR Green I (VWR, 12001-796), and 6 μl NFW. Cycling was performed as follows: 3 min at 95 °C initial denaturation, 1 cycle of 20 s at 98 °C, 15 s at 67 °C, 1.5 min at 72 °C, followed by cycles of 20 s at 98 °C, 1.5 min at 72 °C, and a final extension of 2 min at 72 °C (icon96, n6tec). Amplified products were cleaned with 0.8X SPRIselect beads (Beckman Coulter, B23318) and eluted in 20 μl NFW.

The library was further amplified with the following reaction setup: 25 μl KAPA HiFi HotStart ReadyMix (Roche, 07958935001), 1 μl amplified template (5 ng), 4 μl 5 μM primer mix (quad_ribbon_sc-adapter mix), 5 μl 10X SYBR Green I (VWR, 12001-796), and 15 μl NFW. The following cycling conditions were used: 45 s at 98 °C initial denaturation, followed by cycles of 20 s at 98 °C, 15 s at 66 °C, 1.5 min at 72 °C, and a final extension of 2 min at 72 °C, followed by cleanup with 0.7X SPRIselect beads (Beckman Coulter, B23318) and elution in 30 μl NFW. For both amplification steps, cycle number was determined using slopes-based autonormalization (icon96, n6tec), giving 11 cycles in the first and 6 cycles in the second amplification.

### Barcoded cDNA preparation

Total RNA was extracted from HEK293T cells cultured in RPMI using the RNeasy Plus Mini kit (Qiagen, 74134) following the standard protocol and quantified using the Qubit RNA High Sensitivity kit (Invitrogen, Q32852). The following cDNA synthesis master mix was created: 39 μl total RNA (100 ng/μl), 26 μl 20 μM oligo(dT) reverse transcription (RT) primer, 52 μl 10 mM each dNTP mix (New England Biolabs, N0447L), 52 μl 5X Maxima buffer, 13 μl Maxima H Minus enzyme (ThermoFisher, EP0751), 26 μl 24 μM template-switching oligonucleotide, and 52 μl NFW. Master mix was distributed into 12 different 20 μl reactions on ice. The reactions were incubated at 42 °C for 60 min, then at 85 °C for 10 min. cDNA synthesis reactions were pooled and cleaned with 1X SPRIselect beads (Beckman Coulter, B23318) and eluted in 260 μl NFW.

cDNA amplification master mix was set up as follows: 562 μl KAPA HiFi HotStart ReadyMix (Roche, 07958935001), 45 μl cDNA, 315 μl NFW, and 112.5 μl 10X SYBR Green I (VWR, 12001-796). Master mix (23 μl per well) was distributed into 39 wells, and 2 μl 5 μM unique dual index mix was added. PCR was performed with the following conditions: 45 s at 98 °C initial denaturation, followed by cycles of 10 s at 98 °C, 15 s at 64 °C, 5 min at 72 °C, and a final extension of 5 min at 72 °C. Cycle number was determined using slopes-based autonormalization (icon96, n6tec), with amplification ranging from 16 to 18 cycles. From each PCR, 10 μl was pooled on ice, and the pool was cleaned with 1X SPRIselect beads (Beckman Coulter, B23318) and eluted in 100 μl NFW.

### Single-cell library preparation

The single-cell library (10x Genomics 3′ cDNA from peripheral blood mononuclear cells obtained from AllCells, Lot # 3082436 25/Apr 22) was prepared as described previously^19^. The same full-length cDNA library had been sequenced on PacBio using the Kinnex protocol and on Illumina.

### Simplex library preparation

PCR reactions were set up as follows: 25 μl KAPA HiFi HotStart ReadyMix (Roche, 07958935001), 1 μl library, 4 μl 5 μM primer mix (std-fwd and barcoded primer), 5 μl 10X SYBR Green I (VWR, 12001-796), and 15 μl NFW. The corresponding input amounts for the scaled-down PCR reaction and the same cycling conditions and cycle numbers described above for quadruplex library preparation were used. The barcoded primers were as follows: std-bc44 for the synthetic template, std-rev for the already barcoded pooled cDNA, and std-bc45 for the single-cell library. Amplified products were cleaned with 0.75X SPRIselect beads (Beckman Coulter, B23318), eluted in 25 μl NFW and quantified using Qubit High Sensitivity dsDNA Quantitation kit (ThermoFisher, Q32854) and High Sensitivity D5000 TapeStation ScreenTape (Agilent, 5067-5592). After PCR, amplified libraries were pooled in the same ratios as the quadruplex libraries for dA tailing. The reaction was set up as follows: 50 μl 200 fmol pooled library, 7 μl NEBNext Ultra II End Prep Reaction Buffer and 3 μl NEBNext Ultra II End Prep Enzyme Mix (New England Biolabs, E7546L). The reaction was incubated at 20 °C for 5 min, then 65 °C for 5 min. The reaction was cleaned with 1X AMPure XP Beads (ONT, SQK-LSK114) and eluted in 61 μl NFW.

### Sequencing adapter ligation and ONT sequencing

Ligation of the ONT sequencing adapter was performed following ONT’s instructions, once for the pooled quadruplex libraries and once for the pooled simplex libraries. For each pool, 60 μl library, 5 μl Ligation Adapter (ONT), 25 μl Ligation NB (ONT), and 10 μl Salt-T4 DNA Ligase (New England Biolabs, M0467S) were mixed, and the reaction was incubated at room temperature for 10 min. The reaction was cleaned with 0.4X AMPure XP Beads (ONT, SQK-LSK114) and washed twice by resuspending the library in 250 μl Short Fragment Buffer (ONT, SQK-LSK114) and removing the supernatant. Beads were resuspended in 34 μl Elution Buffer (ONT, SQK-LSK114) at 37 °C for 10 min. R10.4.1 PromethION Flow Cells (ONT, FLO-PRO114M) were primed and loaded following ONT’s standard protocol, with 200 fmol quadruplex library and 50 fmol simplex library loaded and sequenced for 72 h on the PromethION 2 Integrated device (MinKNOW release 25.09.16).

### Basecalling

Reads were basecalled with dorado 2.1.0 using the model dna_r10.4.1_e8.2_400bps_sup@v5.2.0, and reads with mean Q-score below 10 were discarded. Barcoded libraries were pooled before ligation of the ONT sequencing adapter, so that the three quadruplex libraries were sequenced on one flow cell and the three simplex libraries on a second.

### Quadruplex library demultiplexing

For the quadruplex library, reads were assigned to libraries by looking at the pool barcode located between the linker and the TSO sequence at each TSO-TSO junction. The 26bp linker core and the TSO were located by approximate matching (edlib, infix mode; Levenshtein distance up to 5 and 4, respectively), and the sequence between them was searched on both strands for the 8bp BC1 or BC2 barcode, allowing 1 Levenshtein distance, or for the 28bp BC4 barcode extended by the following 4bp of the bulk library dual barcode indexing flank (32bp in total), allowing up to 5 Levenshtein distance. Each junction contributed one vote, and a read was assigned to the library with the most votes.

Reads without a readable pool barcode were assigned based on the sequence following each read 1 adapter match (Levenshtein distance up to 4), which differs between the three library constructs. The 21bp constant sequence of the 5′ index primer was searched for in the next 60bp (Levenshtein distance up to 3): a match starting within 4bp of the adapter indicated the synthetic template, and a match starting 9-20bp from it, leaving room for the 14bp sample barcode, indicated the bulk library. In the absence of a match, a poly(T) run of at least 8bp at the position expected after the cell barcode and UMI indicated the single-cell library. Each adapter match contributed one vote, and the read was assigned to the library with the most votes.

### Simplex library demultiplexing

The simplex reads were assigned to libraries by the barcode located between the 24bp constant primer sequence and the TSO. For each TSO match, the constant sequence was searched for in the adjacent 64bp (Levenshtein distance up to 4) and the sequence between the two was compared with the std-bc44 and std-bc45 barcodes, each taken with the constant nucleotide that follows it (15bp). Reads matching one of them with up to 2 Levenshtein distance were assigned to the synthetic template or the single-cell library, respectively. All remaining reads, including all reads of the bulk library, were assigned by the adjacent-sequence rule described above. Of passing simplex reads, 75.3% were assigned by barcode, 22.4% by adjacent sequence and 2.4% were left unassigned; the two methods disagreed for 0.05% of reads where both were available.

Of passing reads from the quadruplex flow cell, 1.2 million were assigned to the synthetic template, 3.5 million to the bulk cDNA library and 23.9 million to the single-cell library, in line with the pooling ratios; the remaining 2.9 million reads (9.3% of passing reads) were unassigned; of the 174.7 million passing reads from the simplex flow cell, 11.1 million were assigned to the synthetic template, 15.9 million to the bulk cDNA library and 143.6 million to the single-cell library, and 4.1 million (2.4%) were unassigned. On both flow cells 88.3% of reads passed the quality filter (31.5 of 35.6 million quadruplex reads and 174.7 of 197.7 million simplex reads).

### Read structure and copy calling

Adapter sequences (the RT adapter, the template-switching oligonucleotide, the linker and the junction marker) were located along the whole read with edlib (v1.3.9; infix alignment on both strands; maximum Levenshtein distance of 4 for the RT adapter and the template-switching oligonucleotide, 5 for the 26bp linker core and 6 for the junction marker). Clusters of adapter hits (hits within 100bp of each other) were used to split each read into copies if at least 150bp long; isolated internal RT-adapter or TSO hits were not used. Copies within a read were compared pairwise, and reads were classed by the number of copies and by their concordance, defined as a pairwise identity of at least 0.85 between linked copies: copies were grouped by single linkage, and a read was concordant when all of its copies fell into one group, that is, when every copy was connected to the others by at least one pair above the threshold, directly or through another copy. Reads with four concordant copies are referred to as concordant four-copy reads.

### Consensus calling

Copies were oriented to one strand (copies 2-4 are oriented relative to the first), each retaining its own adapters and barcodes, and, given the quality differences and truncation observed between specific copies, combined by quality-weighted partial order alignment with abPOA (pyabpoa v1.5.7; global alignment, heaviest-bundling consensus, per-base Phred scores as weights, adaptive band widened to 150 + 0.02 × sequence length (extra_b = 150, extra_f = 0.02), other parameters at their defaults; copies were added in the order first, third, second, fourth).This was followed by a column-wise revision of the abPOA consensus against the multiple alignment. First, alignment columns for which abPOA emitted no base were filled with the majority base when a strict majority of the copies spanning the column carried a base there. Second, copies were down-weighted (factor 0.35) within 25bp of their own ends and where they agreed with the consensus at fewer than 70% of the preceding 50 columns; when at least one copy was down-weighted, the abPOA base was replaced by the weighted-majority base if the two differed and the latter was supported by at least two copies. Third, sequence covered by a single copy beyond the ends of the other copies was retained up to 500 nt or half the length of the region covered by at least two copies, whichever was larger. For each read the pipeline reports the structure call, the library, the consensus sequence, and the cell barcode and UMI or the sample index.

### Alignment and error rates

Reads from the synthetic template were aligned to the template sequence with edlib (v1.3.9; infix alignment of each sequence within the template on both strands; maximum Levenshtein distance of 35% of the sequence length) and cDNA reads to GRCh38 (primary assembly without alternate contigs, as distributed in the 10x Genomics reference package refdata-gex-GRCh38-2024-A) with minimap2 (v2.31; with options “-ax splice” for ONT reads or “-ax splice:hq” for PacBio reads, “--junc-bed” with the splice junctions of the GENCODE v44 annotation from the same package, “--eqx” “-Y” “-y” “--secondary=no”). For each read, the error rate was calculated as the number of mismatches, insertions and deletions per 100 aligned bases (reference positions covered by the read), with each insertion or deletion counted as one error. For the synthetic template, the first 15 bases of the template, adjacent to the RT adapter, and its poly(A) tail were excluded. For cDNA reads no fixed positions were excluded; unaligned (soft-clipped) read ends, where the poly(A) tail and, in the single-cell library, the cell barcode and UMI lie, and introns were not counted. Values reported are means across reads. Because cDNA reads were compared with the reference genome and not with the sequence of the molecules themselves, their error rates include native sequence variation relative to the reference (germline variants and RNA editing) in addition to reverse transcription, PCR and sequencing errors. Per-copy accuracy was calculated in the same way for individual copies and summarised by the median.

### Index, cell barcode and UMI analysis

For the bulk cDNA library, the two 14 bp indexes of each read were read between their flanking constant sequences and compared with the 39 expected pairs, requiring exact matches. For the single-cell library, cell barcodes and UMIs were compared with the molecules reported by Cell Ranger v7.1.0 from Illumina sequencing of the same library, restricted to the 3,731 called cells, and each read was classed as an exact match of cell barcode and UMI, a match within one or two edits of an Illumina molecule (Levenshtein distance over cell barcode and UMI, a UMI that was not an exact match was accepted only against molecules of the same cell and the same gene as the read’s alignment), a cell barcode match with a UMI not among Illumina molecules, a barcode not among called cells, or no barcode anchor.

### Gene expression

UMI-deduplicated molecules in called cells were counted per gene. Long reads were assigned to the gene with the largest exonic overlap of their primary alignment (reads overlapping no exon to the gene with the largest gene-body overlap, ties were discarded), using the GENCODE v44 annotation of the 10x Genomics reference refdata-gex-GRCh38-2024-A, and unique combinations of cell barcode, gene and UMI were counted. Quadruplex reads were represented by their consensus where one was built and by their first copy otherwise. For Illumina, the molecules reported by Cell Ranger were counted per gene. Counts were normalized to counts per million (CPM). Platforms were compared by Pearson and Spearman correlation of log_10_(CPM + 1) across genes present in both annotations with at least one molecule on either of the two platforms compared (25,426 to 27,960 genes per pair).

### PacBio and Illumina data

PacBio and Illumina data from the single-cell library was generated and analyzed as previously described^19^.

### Statistics and reproducibility

Each pool was prepared once and sequenced on one PromethION flow cell. No statistical tests were used; values are counts, percentages, medians or means as stated. Percentages are of passing reads assigned to each library unless stated otherwise, and error rates are means of per-read rates. The quadruplex flow cell yielded 31.5 million passing reads and the simplex flow cell 174.7 million; numbers per library and read class are given in Supplementary Table 1. Reads with a mean quality below Q10 (11.7% of reads on each flow cell) were excluded from all analyses, and reads not assigned to a library (9.3% and 2.4% of passing reads) from all library-specific analyses. Read structure, synthetic-template error rates, exact-match rates, per-copy accuracy and sample-index matching used all remaining reads, as did gene-level quantification in the single-cell library (23.3 million quadruplex and 143.2 million simplex reads). Error rates against GRCh38 and cell barcode and UMI matching used fixed pseudo-random subsets of reads, selected by a hash of the read identifier. Error rates used 1.2% (quadruplex) and 0.4% (simplex) of single-cell reads and 8% and 3.5% of bulk reads (18,000– 560,000 sequences per read class), excluding sequences without a primary alignment (0.05–1.4%). Cell barcode and UMI matching used 10% (quadruplex) and 3.5% (simplex) of single-cell reads (2.3 and 5.0 million reads). Mismatch spectra used 300,000 randomly selected reads per read class. PacBio analyses used 15% of the segmented reads (13.8 million), of which one third were used for error rates. Consensus and per-copy analyses were restricted to concordant reads. Analyses were run in Python 3.11 with pysam 0.24.1, edlib 1.3.9, pyabpoa 1.5.7, pandas 3.1.1, NumPy 2.4.6 and SciPy 1.17.1, with minimap2 2.31 and SAMtools 1.25; figures were drawn with Matplotlib 3.11.2. Randomization and blinding were not applicable, as the study involved no allocation of samples to groups and all analyses were computational. Runs were not replicated, so no estimate of run-to-run variation is available.

## Author contributions

A.B. and A.M.A. conceived the method. A.B. developed the method, designed the study and performed the experiments. C.G. developed the read-processing and consensus pipeline. C.G. and A.B. analyzed the data and prepared the figures. A.M.A. supervised the study. All authors contributed to writing the manuscript.

## References

1. Amarasinghe, S. L. et al. Opportunities and challenges in long-read sequencing data analysis. Genome Biol. 21, 30 (2020).

2. Wenger, A. M. et al. Accurate circular consensus long-read sequencing improves variant detection and assembly of a human genome. Nat. Biotechnol. 37, 1155–1162 (2019).

3. Li, C. et al. INC-Seq: accurate single molecule reads using nanopore sequencing. GigaScience 5, s13742-016-0140–7 (2016).

4. Kokoris, M. et al. Sequencing by Expansion (SBX) – a novel, high-throughput single-molecule sequencing technology. 2025.02.19.639056 Preprint at 10.1101/2025.02.19.639056 (2025).

5. McGee, S. R. et al. Short-Read Sequencing Benchmarking with Donor-Specific Assemblies. 2026.06.24.734333 Preprint at 10.64898/2026.06.24.734333 (2026).

6. Koren, S. et al. Gapless assembly of complete human and plant chromosomes using only nanopore sequencing. Genome Res. 34, 1919–1930 (2024).

7. Jain, M., Olsen, H. E., Paten, B. & Akeson, M. The Oxford Nanopore MinION: delivery of nanopore sequencing to the genomics community. Genome Biol. 17, 239 (2016).

8. Wang, Y., Zhao, Y., Bollas, A., Wang, Y. & Au, K. F. Nanopore sequencing technology, bioinformatics and applications. Nat. Biotechnol. 39, 1348–1365 (2021).

9. Do we still need Illumina sequencing data? Evaluating Oxford Nanopore Technologies R10.4.1 flow cells and the Rapid v14 library prep kit for Gram negative bacteria whole genome assemblies. https://cdnsciencepub.com/doi/10.1139/cjm-2023-0175.

10. Soto-Serrano, A. et al. Matching excellence: Oxford Nanopore Technologies’ rise to parity with Pacific Biosciences in genome reconstruction of non-model bacterium with high G+C content. Microb. Genomics 10, 001316 (2024).

11. Deng, D. Z. Q. et al. R2C2 + UMI: Combining concatemeric and unique molecular identifier–based consensus sequencing enables ultra-accurate sequencing of amplicons on Oxford Nanopore Technologies sequencers. PNAS Nexus 3, pgae336 (2024).

12. Schimke, K. D. & Vollmers, C. Sequencing complete plasmids on Oxford Nanopore Technologies sequencers using R2C2 and Chopper. PLOS ONE 21, e0345168 (2026).

13. Volden, R. & Vollmers, C. Single-cell isoform analysis in human immune cells. Genome Biol. 23, 47 (2022).

14. Volden, R. et al. Improving nanopore read accuracy with the R2C2 method enables the sequencing of highly multiplexed full-length single-cell cDNA. Proc. Natl. Acad. Sci. 115, 9726–9731 (2018).

15. Al’Khafaji, A. M. et al. High-throughput RNA isoform sequencing using programmed cDNA concatenation. Nat. Biotechnol. 42, 582–586 (2024).

16. Spealman, P., Burrell, J. & Gresham, D. Inverted duplicate DNA sequences increase translocation rates through sequencing nanopores resulting in reduced base calling accuracy. Nucleic Acids Res. 48, 4940–4945 (2020).

17. Blanco, L. et al. Highly efficient DNA synthesis by the phage phi 29 DNA polymerase. Symmetrical mode of DNA replication. J. Biol. Chem. 264, 8935–8940 (1989).

18. Rodríguez, I. et al. A specific subdomain in φ29 DNA polymerase confers both processivity and strand-displacement capacity. Proc. Natl. Acad. Sci. 102, 6407–6412 (2005).

19. Webber, J. T. et al. Multi-platform evaluation and optimization of single-cell RNA isoform sequencing. 2025.02.22.639662 Preprint at 10.1101/2025.02.22.639662 (2025).

