## Supplementary Figures for "Quadruplex library construction enables accurate four-copy consensus sequencing"

Quadruplex flow cell: duty time plot

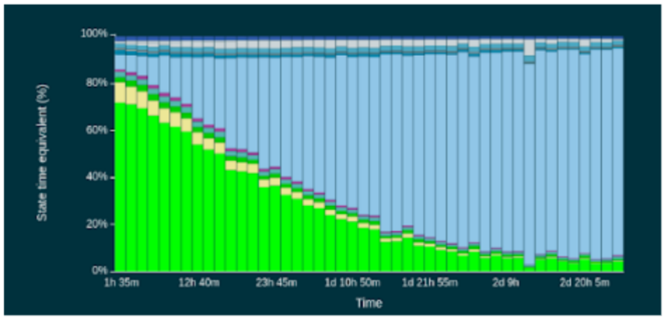


Simplex flow cell: duty time plot

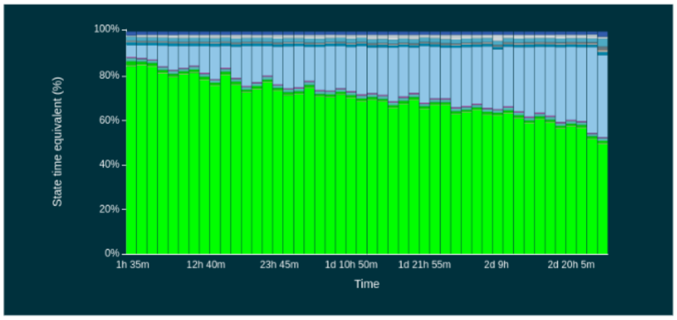


Quadruplex flow cell: pore state plot

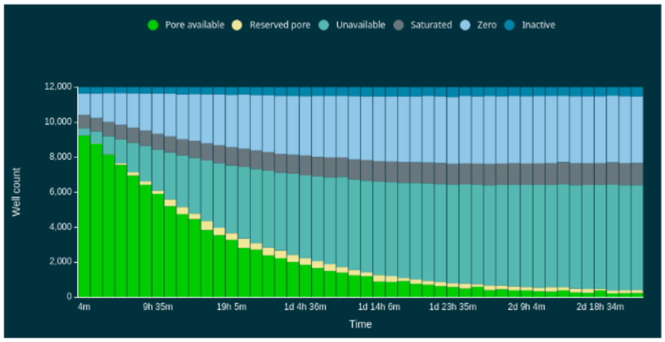


Simplex flow cell: pore state plot

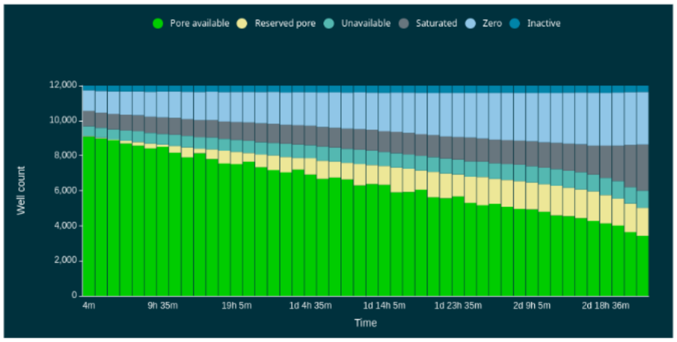


Supplementary Fig. 1. Duty time and pore state plots for simplex and quadruplex flow cells.

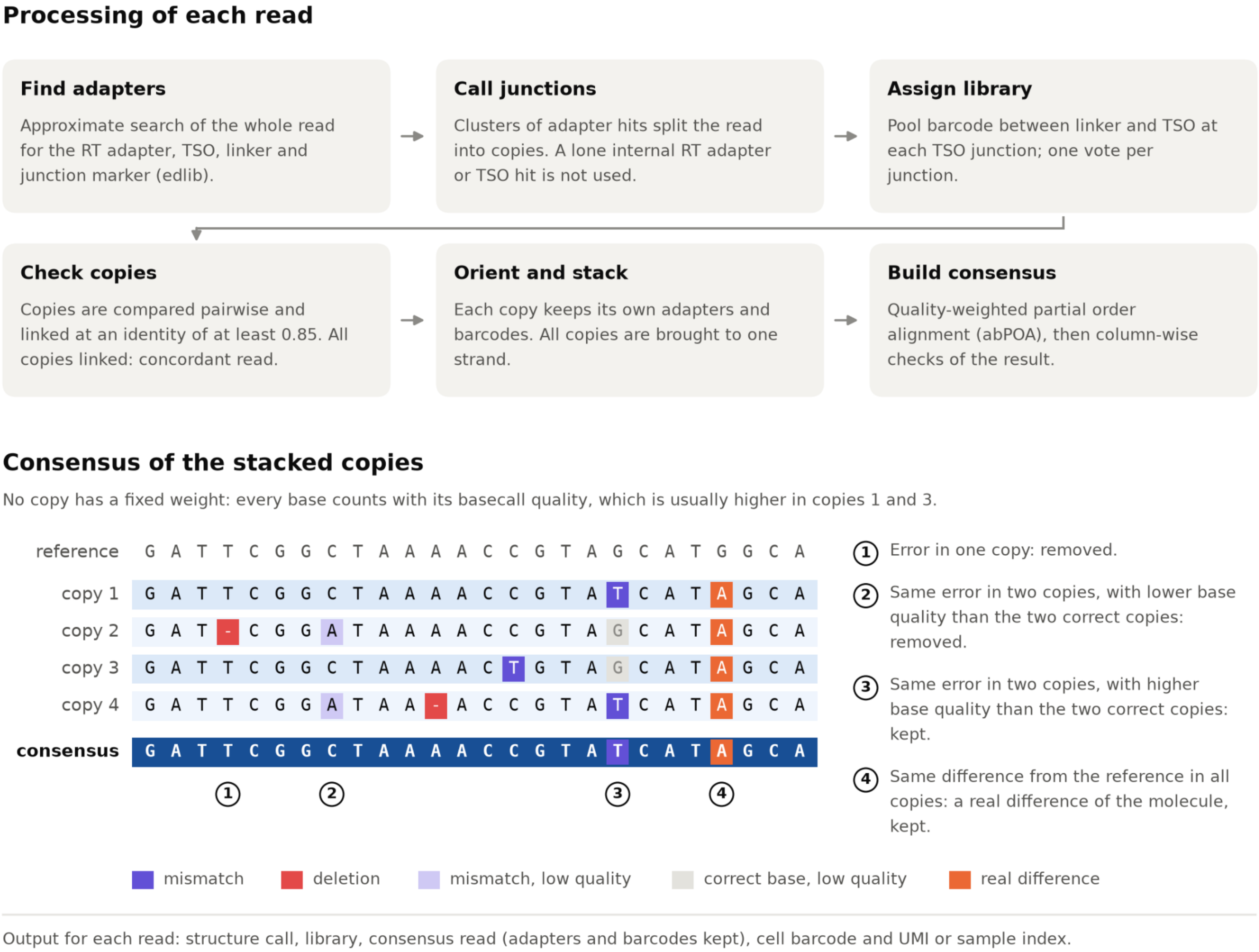



Supplementary Fig. 2. Diagram of quadruplex read processing and consensus basecalling.

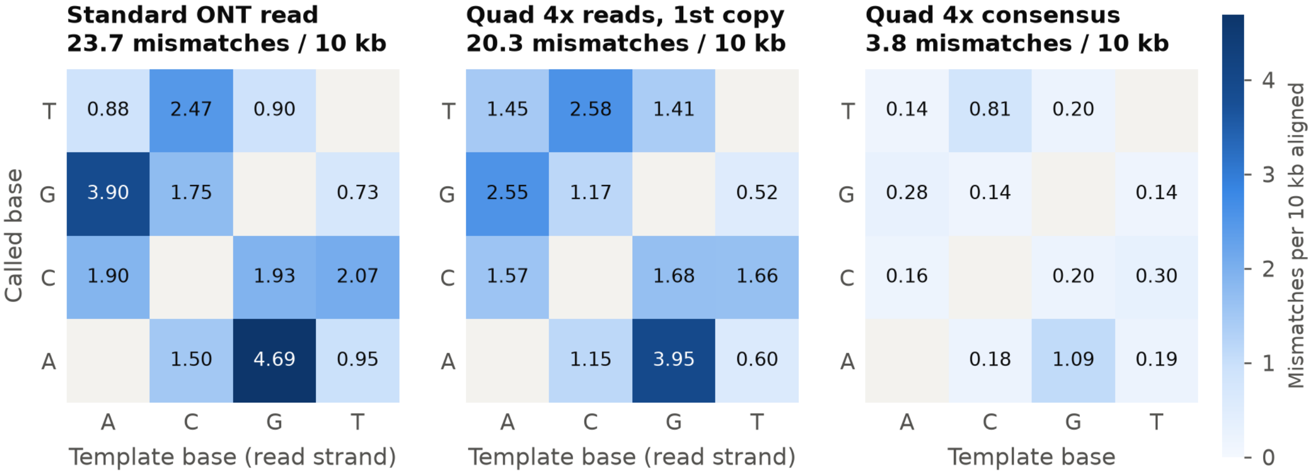



Supplementary Fig. 3. Frequency of each mismatched base (occurrences per 10 kb aligned bases) for simplex, first copy quadruplex, and 4-copy consensus quadruplex reads.

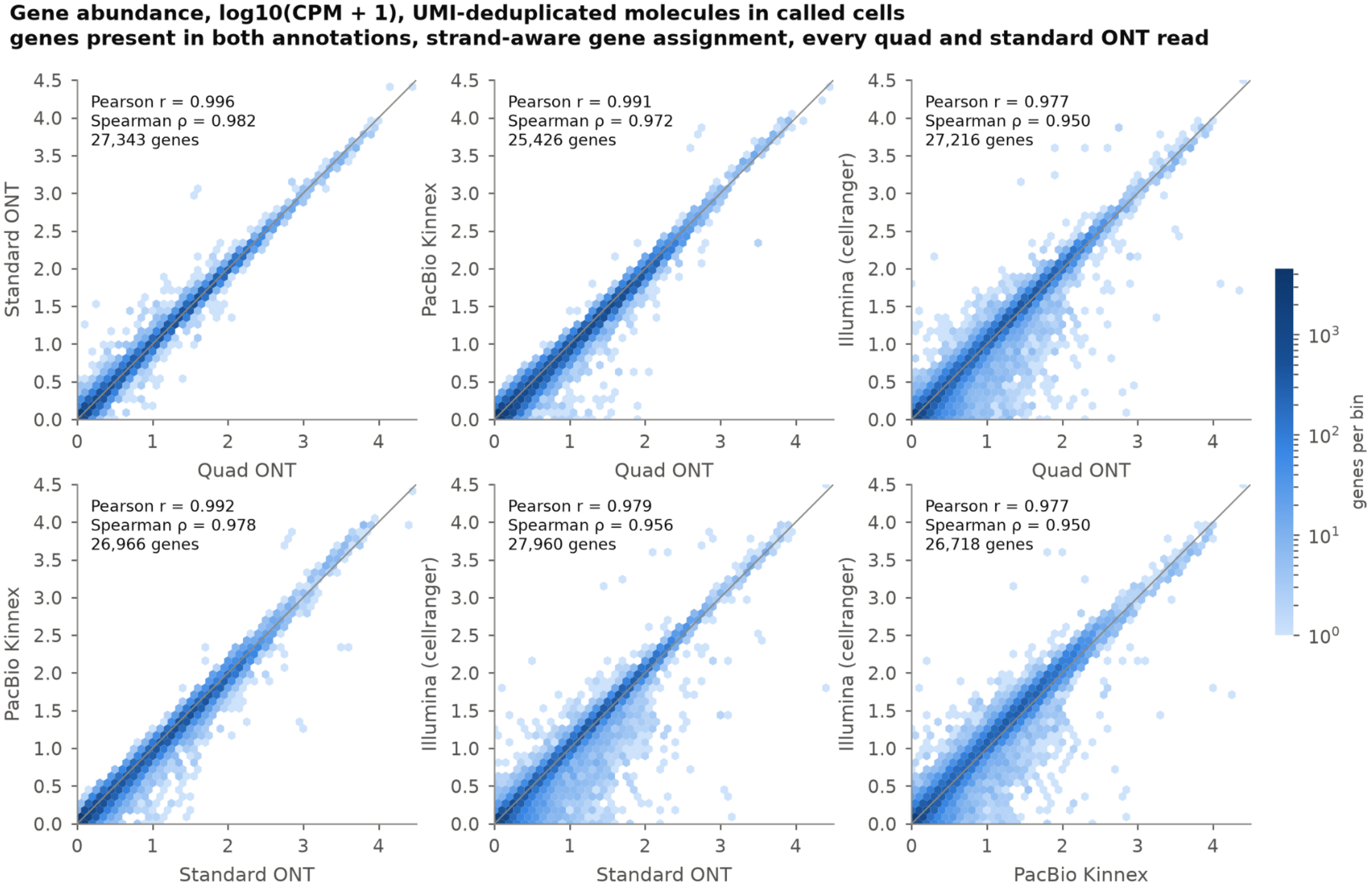


Supplementary Fig. 4. Gene abundance, $\log_{10}$(CPM+1) for UMI-deduplicated molecules in called cells, for: simplex ONT, quadruplex ONT, PacBio, and Illumina data.

Supplementary Table 1. Number of reads assigned to each cell, and the percent of reads within each library with 0, 1, 2, 3, 4, or 5+ insert copies.

| library | Number of reads | No insert (%) | 1 copy (%) | 2 copies (%) | 3 copies (%) | 4 copies (%) | 5+ copies (%) | 4 clean copies (%) |
| --- | --- | --- | --- | --- | --- | --- | --- | --- |
| synthetic | 1215965 | 1.647 | 8.294 | 19.759 | 16.496 | 50.3 | 3.503 | 45.334 |
| bulk | 3452964 | 2.195 | 9.957 | 21.066 | 17.953 | 45.132 | 3.698 | 39.308 |
| single-cell | 23863147 | 2.151 | 10.022 | 18.575 | 24.507 | 38.734 | 6.009 | 30.466 |
| unassigned | 2919552 | 37.594 | 60.375 | 1.569 | 0.277 | 0.087 | 0.098 | |
